# Measuring Spatially Resolved Metabolic Enzyme Activity in Reproductive Tissues

**DOI:** 10.64898/2026.12.06.771704

**Authors:** Ethan L. Carrow, Maya Slaughter, Christopher B. Geyer, Cameron A. Schmidt

## Abstract

Reproductive tissues are metabolically heterogeneous, comprising distinct cell populations with physiological states that depend on their spatial organization and interactions with neighboring cells. Current methods for studying cellular metabolism often require tissue dissociation or rely on molecular abundance measurements rather than biochemical activity. Here, we describe a straightforward, low-cost, adaptable histochemical method for spatially resolving oxidoreductase enzyme activity in unfixed reproductive tissues. The method couples substrate-dependent reduction of nitroblue tetrazolium to insoluble formazan with fluorescent co-labeling of cellular or subcellular structures, enabling spatial segmentation and relative quantification of enzyme activity. We describe procedures for cryopreservation of delicate reproductive tissues, endpoint and time-series activity assays, and computational image analysis. Using lactate dehydrogenase (LDH) activity in the mouse seminiferous epithelium as a proof of concept, we demonstrate spatial differences in enzyme activity across spermatogenic compartments and epithelial stages, as well as genotype-associated differences in activity in mice lacking testis-specific lactate dehydrogenase C (LDHC). The method can be readily tailored to investigate alternative oxidoreductase reactions by choosing specific reaction substrates and cofactors. The method’s adaptability is demonstrated using succinate dehydrogenase activity staining. This relatively low-cost and straightforward approach provides a practical complement to spatial omics technologies for generating and testing hypotheses concerning the functional metabolic organization of reproductive tissues.

## Introduction

Reproductive tissues are among the most dynamic and complex in the animal body, consisting of numerous distinct cell types that occupy environmentally sensitive physiological states or tightly regulated endocrine functions. In the gonads, somatic cells and germline cells coexist in intricate cell-to-cell interaction networks that support the unique programs of meiosis and gamete differentiation [1]. For example, in the mammalian testis, tight junctions between Sertoli cells establish the blood testis barrier (BTB, also termed the basal ectoplasmic specialization), which functionally subdivides the epithelium into basal and adluminal compartments. The BTB restricts diffusion of circulating metabolites into the adluminal compartment, presumably driving the dependence of adluminal germ cells (meiotic spermatocytes and postmeiotic spermatids) on Sertoli cell-derived metabolic substrates as the unique metabolic requirements of these germ cells shift during meiosis and spermiogenesis [2,3]. Whether these metabolic shifts hold regulatory implications for meiotic initiation remains unresolved. Similarly complex interactions persist in a variety of other contexts, highlighting the importance of studying metabolic configurations with single-cell resolution in complex reproductive tissues [4–7].

Experimental study of cell type-specific metabolic configurations has generally relied on tissue dissociation and cell isolation, which remove the cells from their native spatial context [5]. Recent advances in analyte detection technology and large-scale data analysis enable spatial measurement of highly multiplexed RNA, protein, and metabolite distributions within intact tissues[7]. Though these techniques are extremely useful, they remain technically challenging and, in many cases, cost-prohibitive, especially for repeated measures or large numbers of samples. Additionally, quantification of the distribution or abundance of molecules within complex tissues is only one dimension of the organizational picture, and these methods only provide a static ‘snapshot’ that ultimately lacks time-resolved information. Here, we describe a straightforward, low-cost, and highly flexible method for quantifying selective oxidoreductase enzyme activities in complex reproductive tissues, using the distribution of LDH activity in the seminiferous epithelium of the mouse testis as an illuminating example. We provide methods for cryopreserving delicate unfixed tissue, endpoint and time-series activity assays, and a general workflow for computational data analyses. Finally, as a proof of concept, we present representative results comparing LDH activity distributions across various developmental stages of the seminiferous tubules, as well as a comparative analysis using mice lacking the testis-specific *Ldhc* gene.

### Materials

Reagents, supplies, and equipment are listed in Supplementary Table 1.

### Before you begin

Ensure all appropriate institutional permissions and approvals required to work with vertebrate animals are obtained prior to beginning the protocol detailed below. Adult male outbred CD-1 mice were obtained from Charles River (Raleigh, NC, USA) and used at 12-16 weeks of age. *Ldhc* knockout (KO) mice (B6.129S6-Ldhc<tm1Erg>) were originally generated in the Eddy laboratory [8]. All mice received care in accordance with the guidelines set by the National Research Council Guide for the Care and Use of Laboratory Animals. The Institutional Animal Care and Use Committee of East Carolina University approved all experimental procedures (approval A3469-01). Mice were maintained on a 12-hour light/dark cycle and had access to water and food ad libitum.

### Preparation of reagents and solutions Embedding gradient

Purpose: Cryopreservation of mouse testes in optimal cutting temperature (O.C.T.) media is comparatively difficult because of the tissue’s delicate nature and high water and lipid content. The testicular capsule does not readily bond with the O.C.T. polymer during freezing unless it is first exposed to a gradient of increasing concentrations prior to final embedding.

1. Prepare 1X phosphate-buffered saline (PBS).
2. Prepare three 1.7 mL tubes: T1., 1,000 µL buffer; T2, 500 µL buffer plus 500 µL O.C.T. compound (ensure it is well-mixed); and T3, 1,000 µL O.C.T. compound. Maintain these tubes in a 37°C bead (or water) bath during tissue immersion.

### Base assay buffer (Buffer A)

Purpose: This will serve as the base working buffer to which other components will be added for fluorescent labeling and/or enzymatic activity staining in unfixed tissue. It contains 5% PVA by weight/volume.

1. Add 16 mL of 0.2 M Tris-HCl, pH 7.2, and approximately 30 mL deionized water to a beaker or graduated cylinder with a magnetic stir bar, reserving approximately 4mL of water for final adjustment to 50 mL. Stir at 200–400 revolutions per minute (RPM) throughout preparation.
2. Add 3.5 mg sodium azide (1.08 mM) and 50 mg anhydrous magnesium chloride (10.5 mM). Continue stirring until both reagents dissolve.
3. Heat the solution to 60°C and add 2.5 g polyvinyl alcohol (PVA) in portions of no more than 500 mg at a time. Allow most of each portion to dissolve before adding the next.
4. After adding all PVA, cover the beaker and stir until the solution is homogeneous. If PVA remains undissolved after 10 min, increase the temperature to 80°C to complete dissolution.
5. Bring the solution to 50 mL with reserved deionized water. Adjust pH to 7.0–7.2 using 1.0 M sodium hydroxide, then store in an airtight container at 4°C.

### LDH activity staining solution

Purpose: Addition of these reagents to Buffer A will result in deposition of insoluble dye in the tissue where substrate-supported oxidoreductase activity is present (e.g., dehydrogenases or cytochrome c reductases). LDH is assessed here as an example. The general reaction scheme and representative controls are illustrated (Figure 1A-D).

**Figure 1.**
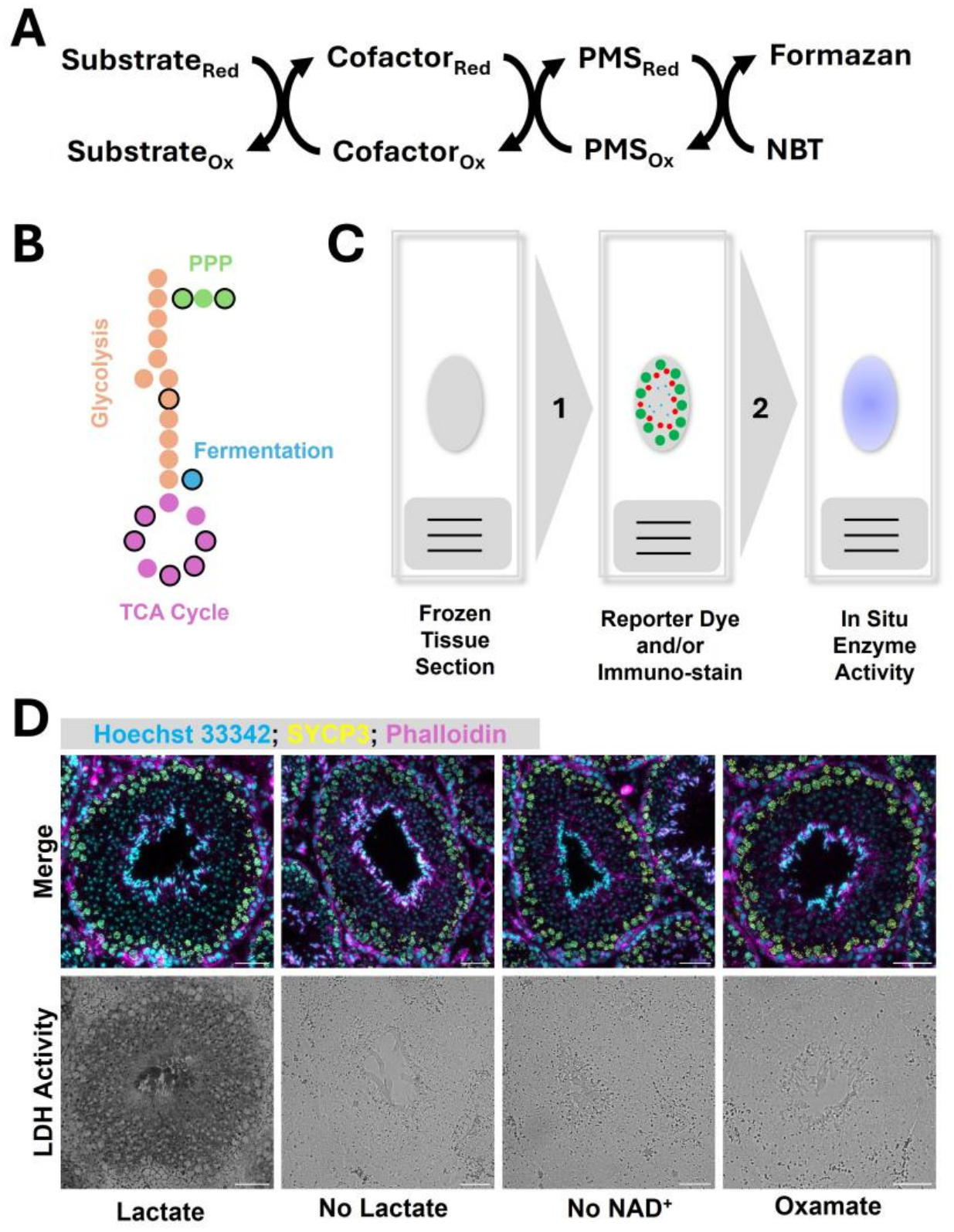
Diagram of the general method and controls. (A) Reaction scheme diagram. Red = reduced, Ox = oxidized. PMS = 1-methoxy-5-methylphenazinium methyl sulfate. NBT = nitro blue tetrazolium. (B) Diagram highlighting oxidoreductase reactions in central carbon metabolism (dark outlined circles). PPP = pentose phosphate pathway. (C) Diagram of the general method: 1) frozen unfixed tissue sections are stained with fluorophore-conjugated reporter dyes or with direct immunofluorescence for cell markers; 2) the NBT reaction is used with specific substrates and cofactors to detect localized oxidoreductase activity (purple). (D) Example of appropriate controls for the activity staining. Substrate-free control (No lactate), cofactor-free (No NAD^+^), and competitive inhibitor control (lactate + sodium oxamate). Scale bars = 50 µm.

1. Prepare nitroblue tetrazolium chloride (NBT) working stock by dissolving 25 mg NBT in 500 µL of 70% dimethylformamide in deionized water. The resulting 50 mg/mL stock supplies 1 mg NBT in 20 µL.
2. Transfer 5 mL of Buffer A to a 15-mL tube and place it in a 60°C water bath for 3-5 mins. Add 56 mg sodium D-L-lactate in small portions and vortex to mix until the crystals completely dissolve before the next addition (final concentration 100 mM).
3. Add 1 mg oxidized β-nicotinamide adenine dinucleotide (NAD^+^) (0.30 mM) and 0.76 mg 1-methoxy-5-methylphenazinium methyl sulfate (PMS; 0.45 mM). Mix by vortexing or place on a tube rotator until both reagents dissolve. *Note: PMS facilitates the one electron reduction of NBT, speeding the reaction considerably. The assay can be performed without PMS, particularly if reaction thermodynamics are of interest. For example, it may be desirable to perform the reaction with varying ratios of oxidized/reduced cofactor; in this case, exclude PMS*.
4. Add 20 µL NBT stock and mix (final concentration 0.25 mM). Record the preparation date and discard unused LDH activity solution after 7 days if not used. Protect from light during storage (PMS is light-sensitive). Ensure that institutional regulations and guidelines regarding hazardous waste storage and removal are appropriately followed.

### Succinate Dehydrogenase activity staining solution

Purpose: This sub-procedure highlights the flexibility of the assay. By changing the substrate and/or cofactor used in the reaction, any desired oxidoreductase enzyme activity can be assessed. Oxidoreductase enzymes comprise key steps in nearly all metabolic pathways and are particularly represented in the catabolic reactions of central carbon metabolism.

1. Prepare nitroblue tetrazolium chloride (NBT) working stock by dissolving 25 mg NBT in 500 µL of 70% dimethylformamide in deionized water. The resulting 50 mg/mL stock supplies 1 mg NBT in 20 µL.
2. Transfer 5 mL of Buffer A to a 15 mL tube and place it in a 60°C water bath for 3-5 mins. Add 680 mg disodium succinate hexahydrate (MW 270.12 g/mol) in small portions, vortexing until the crystals completely dissolve before the next addition (final concentration 503.4 mM).
3. Add 0.76 mg 1-methoxy-5-methylphenazinium methyl sulfate (PMS; 0.45 mM). Mix by vortexing, or place on a tube rotator, until dissolved. *Note: it is not necessary to add a cofactor for this reaction because the SDH reaction does not require one*.
4. Add 20 µL NBT stock and mix (final concentration 0.25 mM). Record the preparation date and discard unused LDH activity solution after 7 days if not used. Protect from light during storage (PMS is light-sensitive). Ensure that institutional regulations and guidelines regarding hazardous waste storage and removal are appropriately followed.

### Reporter dyes and direct immunofluorescence

Purpose: Pre-staining the sections with indicator dyes or antibodies that target specific biomarkers enables co-segmentation of specific tissue or subcellular regions of interest (ROI’s) with the desired enzyme activity. For example, co-staining with Hoechst 33342 and LDH activity enables digital segmentation of nuclear from non-nuclear LDH activity.

1. 200 µL of fluorescent labeling solution should be prepared per slide in Buffer A.
2. For every 200 µL of staining solution, add 1 µL of 1 mg/mL Hoechst 33342 stock (1:200 dilution; 5 µg/mL).
3. Add 0.8 µL of fluorophore-conjugated phalloidin (1:250 dilution; final concentration of 0.5 µg/mL).
4. Add 1 µL of directly-labeled antibody against synaptonemal complex protein 3 (SYCP3; 1:200; Abcam ab205846), bringing the mixture to 200 µL with buffer.

*NOTE: Hoechst labels nuclei, phalloidin labels filamentous actin, and SYCP3 immunolabeling identifies meiotic spermatocytes. Phalloidin labeling of peritubular myoid cells can be used to delineate seminiferous tubule boundaries. Direct immunofluorescence is used here to minimize the incubation time compared to indirect immunofluorescence (IIF). IIF may be used instead, but the enzyme activity should be assessed both before and after overnight incubations common to IIF approaches to ensure there is no loss of enzyme activity over time*.

### Collection and embedding of whole mouse testes

*Note: borosilicate glassware or appropriate metal containers should be used for tissue freezing steps to ensure that they can safely be submerged in liquid nitrogen without breaking*.

*Caution: Liquid nitrogen poses risks of severe frostbite and/or asphyxiation; always use appropriate personal protective equipment like gloves and eye protection and follow approved lab safety procedures*.

1. Prepare several squares of aluminum foil. Pre-label them using a permanent marker to indicate the tissue that each will hold. These will be folded around the tissue blocks for storage.
2. Fill two liquid nitrogen containers approximately one quarter full. Suspend a borosilicate beaker containing 50–100 mL of 2-methylbutane (isopentane) in the liquid nitrogen. This will cause the isopentane to reach its freezing point, at which point opaque white crystals will begin to form on the bottom of the beaker.
3. Place an empty borosilicate beaker floating in the second liquid nitrogen container. The purpose of this beaker is for cold storage of collected tissue without immersion prior to transferring to a -80°C freezer.
4. Collect testes into pre-warmed 1X PBS at 37°C using approved euthanasia and dissection procedures. Keep isolated tissue in collection buffer until embedding. For the embedding gradient workflow, maintain the collection buffer at 37°C.
5. Transfer the testis to T1 for 2 minutes at 37°C. Invert the tube 3–5 times after transferring the tissue.
6. Transfer the testis to T2 for 2 minutes at 37°C. Invert the tube 3–5 times after transferring the tissue.
7. Transfer the testis to T3 for 2 minutes at 37°C. Invert the tube 3–5 times after transferring the tissue.
8. Transfer the testis to a plastic cryomold and cover it with O.C.T. compound. Leave it in the mold for 2 min. The mold dimensions should enable the tissue to be completely submerged.
9. Using large hemostats or tweezers, hold the plastic cryomold on the surface of the cooled liquid isopentane until the O.C.T. becomes opaque. Wait an additional 30 seconds to ensure that the internal portion is also frozen. *Note: the isopentane is at the correct freezing temperature when a few observable crystals form at the bottom of the liquid; if crystals do not form or the isopentane freezes completely, the freezing temperature will be suboptimal, resulting in tissue damage*.
10. Pre-wrap the frozen block in Parafilm, then wrap in a prelabelled aluminum foil square by placing the tissue in the middle, folding the top and bottom down in thirds, and folding the remaining edges to the middle. Transfer to the dry beaker in liquid nitrogen until subsequent transfer to −80°C, where the tissue may remain for up to approximately six months before cryosectioning. *Note: the Parafilm enables long-term storage without the block becoming brittle. Blocks tend to fracture during sectioning if this step is not included*.

### Cryosectioning

1. Equilibrate the frozen tissue block in the cryostat for 20 min. Maintain the cryostat chamber at or below −20°C throughout sectioning.
2. Cut 6 µm-thick sections and collect them onto pre-labeled charged microscopy slides.
3. Inspect cryosections using a phase contrast or simple compound microscope to check for tears or freeze/thaw damage. Select intact sections for staining.
4. Store sectioned slides at −20°C for at least 24 hours prior to staining (can be stored for several weeks).

### Fluorescent counterstaining and direct immunofluorescence

1. Apply 200 µL of fluorescent labeling solution to each slide. Incubate for 45 minutes at room temperature before proceeding to LDH activity staining procedure.
2. Wash three times in Buffer A. Keep at least 100 µL of liquid over the tissue during labeling and subsequent slide handling. Do not allow sections to dry during wash steps. *Note: Use of alternative buffers without polyvinyl alcohol resulted in rapid degradation of tissue structure. For this reason, it is important to use Buffer A during wash steps*.

*NOTE: The fluorophore conjugates for reporter dyes and antibodies are flexible and can be tailored to the specific microscope setup and needs of the experiment. Alternative reporters can be used to provide the desired cell type or structure identification*.

**Option 1A: Endpoint assay (Figure 1A-C)**

*NOTE: The endpoint assay uses 45 minutes of fluorescent labeling followed by 20 minutes of activity staining at 37°C. This method is ideal for qualitative comparison of activity distribution between tissues or experimental conditions. It is particularly amenable to assays involving many samples or conditions due to ease of setup*.

1. Pre-warm the activity solution in a bead or water bath at 37°C.
2. The reaction will proceed much more quickly at 37°C than at room temperature. Adjust incubation times accordingly, and optimize them individually for specific tissues or reactions. To tightly control the reaction conditions, a slide warmer, dry incubator, or Peltier-controlled thermal stage may be used. In any case, the incubation temperature and other conditions should be kept as uniform as possible across samples to avoid confounding the staining intensity.
3. Place fluorescently labeled slides on the slide warming device (if used) and aspirate the Buffer A covering the sections using a micropipette. Immediately add enough LDH enzyme activity assay solution to cover each section (approximately 200 µL).
4. Begin assay timing when activity solution contacts the tissue. Protect the slides from light during incubation. Incubate for approximately 20 minutes at 37°C. Incubate for approximately 90 minutes at room temperature. *Note: these are starting points that should be optimized according to specific conditions*.
5. Aspirate the activity solution and wash twice for 2 minutes per wash with ice-cold Tris-HCl buffer (0.2 M). *Note: it is important to use Tris-HCl buffer rather than the PVA-containing Buffer A. The PVA may form small crystals that are visible under light microscopy, which can cause artifacts. These must be washed off prior to imaging. Additionally, the Tris-HCl buffer must be ice-cold to stop the reaction*.
6. Inspect the wash buffer after the second wash and repeat washing until it is clear.
7. Wipe excess liquid from the slide around the tissue using lint-free paper without drying the section. Mount with antifade mounting medium (e.g., commercial mounting reagent or 90% glycerol/10% 1X PBS solution) and apply a No.1 coverslip.
8. Acquire endpoint images with a light microscope equipped for epifluorescence and brightfield transillumination imaging. In this report, a 20X objective with a numerical aperture of 0.4 and a monochrome camera were used. Acquire fluorescent labels and activity-stained images from the same tissue field without adjusting the stage position to ensure the images are superimposable.
9. Keep camera gain, exposure time, and illumination constant within each fluorescence channel across comparable images. Keep gain and exposure constant for comparable brightfield activity images.
10. Acquire a brightfield background image from a tissue-free area of each slide. Compare background median grayscale values to assess illumination consistency across slides. *Note: This background image can also be used to normalize for the microscope settings if imaging is performed across different days or with different settings*.

### Assay controls (Figure 1D)

Purpose: To assess the reaction specificity, three controls should be included during assay development and optimization: 1) no substrate, 2) no cofactor (if applicable), and 3) specific oxidoreductase inhibitor (if available). Example LDH reaction controls are detailed below.

1. Prepare a no-substrate control by omitting only sodium D-L-lactate from the LDH activity staining solution.
2. Prepare a no-cofactor control by omitting only NAD^+^ from the activity solution.
3. Prepare a specific inhibitor control by adding sodium oxamate (100 mM; competitive inhibitor of LDH) to the LDH activity staining solution.

*NOTE: All three controls should be included during initial reaction setup when new substrates are used. The substrate and inhibitor should be selected based on specificity for the chosen oxidoreductase reaction. In this case, the cofactor is NAD*^*+*^. *In other cases, it may be NADP*^*+*^, *for example, the glucose-6-phosphate dehydrogenase reaction. Other reactions may not require a cofactor at all, for example, the succinate dehydrogenase reaction*.

### Option 1B: Alternate reaction design (Figure 2A-B)

Purpose: Using NBT reduction to formazan is a flexible way to detect oxidoreductase activity by simply modifying the reaction conditions. To assess an alternative reaction, you can modify the substrate, cofactor, or reaction conditions, such as pH. Here we modify the reaction conditions to perform an endpoint assay of succinate dehydrogenase activity (an enzyme of the TCA cycle and respiratory chain located in the mitochondrial matrix).

**Figure 2.**
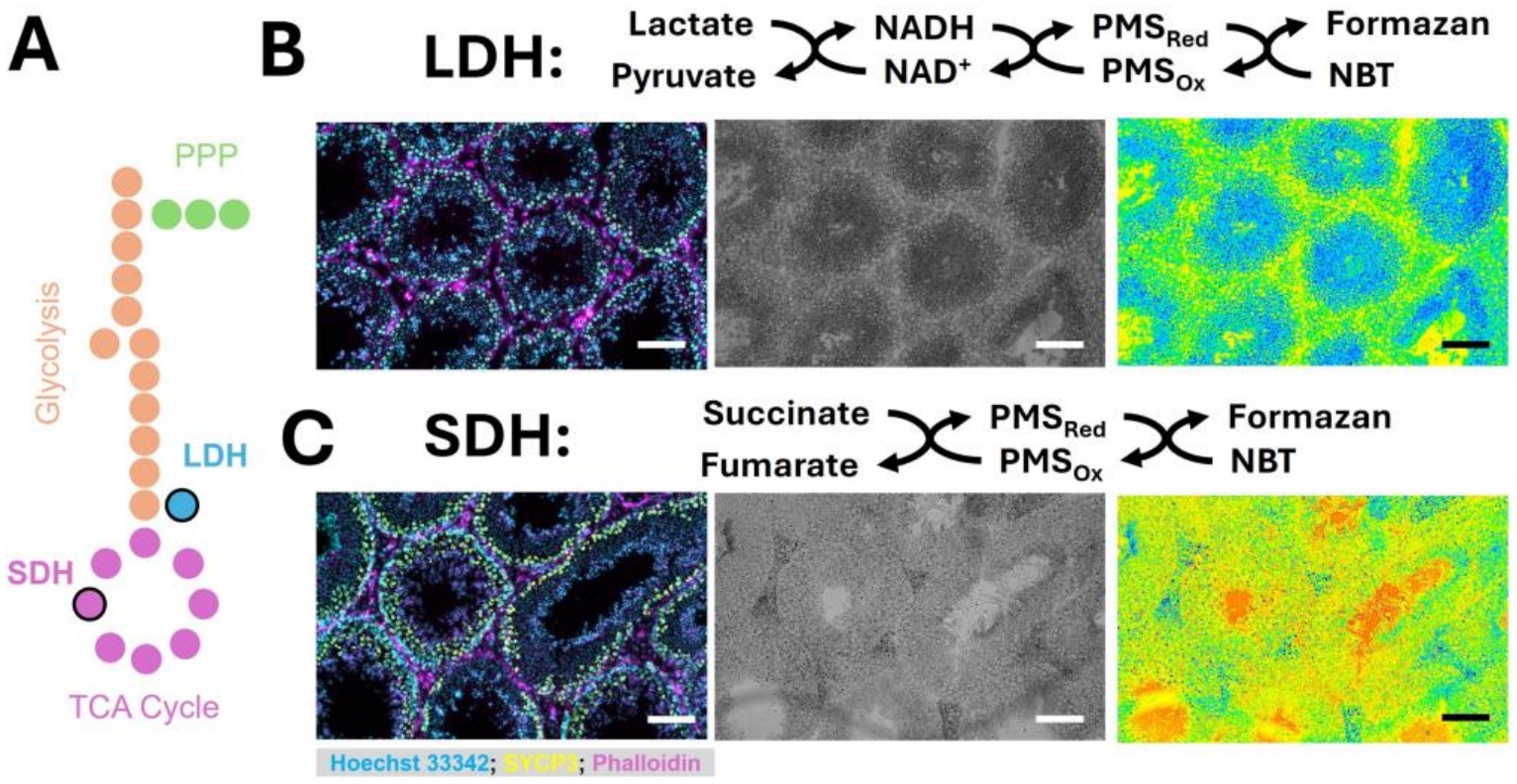
Endpoint assays and reaction swapping. (A) Diagram of central carbon metabolism with target oxidoreductase reactions indicated (dark outlined circles). (B) Sample reaction scheme and endpoint outcomes for the LDH endpoint assay in sections of mouse testis. Combined fluorescence image with nuclei (Hoechst 33342), synaptonemal complex protein 3 (SYCP3), and filamentous (F)-actin (Phalloidin). Grayscale image of endpoint formazan deposition intensity. Grayscale image represented with a 16-color lookup table to highlight the intensity distribution, with white = 255 and dark blue = 0. (C) Same as in (B), but staining was performed for the succinate dehydrogenase reaction as indicated. Scale bars = 100 µm.

1. Prepare the reaction conditions and acquire images as described in Option 1A but use the succinate dehydrogenase activity staining solution rather than the LDH activity staining solution.
2. Image acquisition remains the same as described in Option 1A.

### Option 2: Time-series assay (Figure 3A-C)

*Purpose: The endpoint assays described above capture relative staining intensity when spatial comparisons across tissues samples are the primary measurement of interest. The assay design can also be minimally altered to facilitate capturing reaction rates by repeatedly imaging as the reaction proceeds. Coupled with an experimental design that assessed a range of substrate concentrations, this approach can measure enzyme kinetics directly in complex tissues at single-cell resolution*.

**Figure 3.**
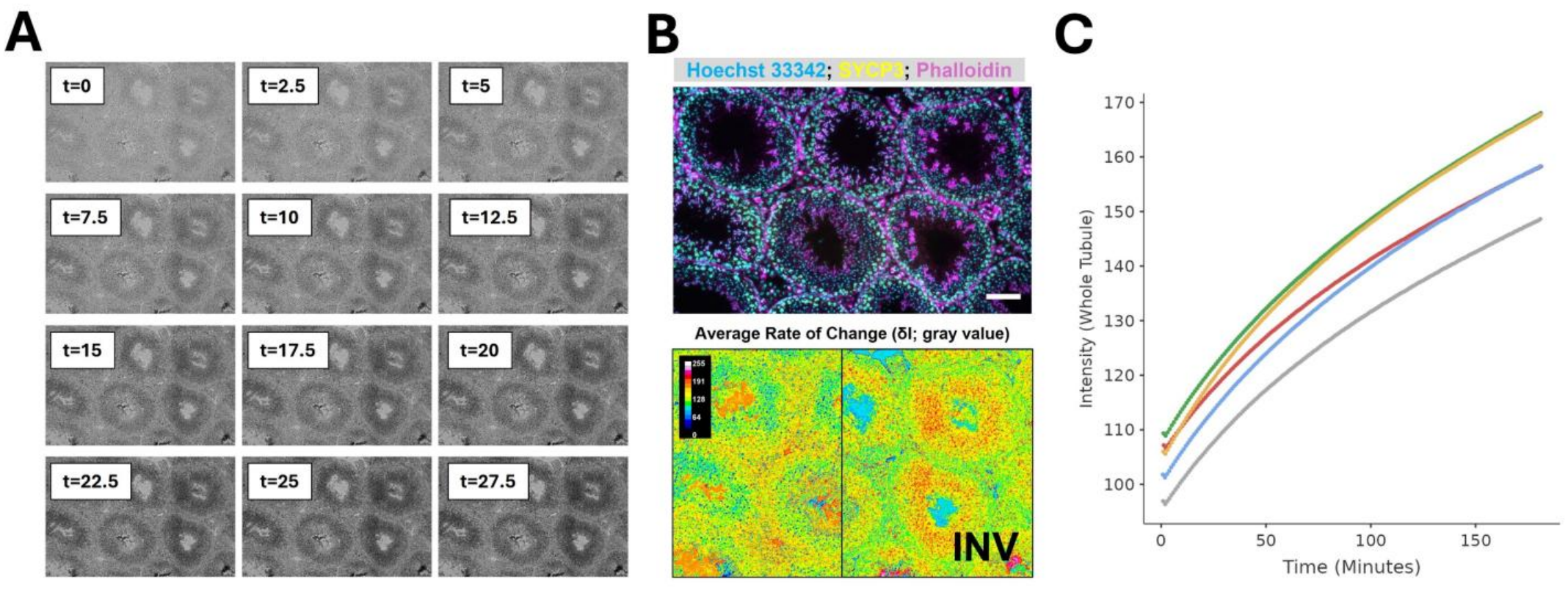
Time-series assays. (A) Grayscale images of formazan intensity as the LDH reaction progresses over the indicated times (in minutes). (B) Combined fluorescence counterstain image and the average rate of change of formazan intensity from (A) mapped pixelwise onto an image via z-projection (white = 255 gray value and dark blue = 0 gray value; left side). The right side of the image demonstrates the effect of inverting the 16-color lookup table to represent the darkening signal as an increasing rate of change. Scale bar = 100 µm. (C) Example graph of the five representative seminiferous tubule ROIs segmented from the images in the time series (sampled every 10 seconds for 30 minutes).

1. Cut a silicone spacer (0.81 mm thick in this report) with matching double-sided adhesive layers into a 5 × 2 cm rectangle with a 1.5 × 1.5 cm central opening. Attach adhesive to both faces, leaving the outward-facing release liners in place. *Note: the purpose of the spacer is to create a protected volume of liquid around the tissue section. This can be done in a number of ways, including the use of commercial depth chamber slides with removable coverslips or microfluidics devices. The approach used here is advantageous because it is both cost effective and simple*.
2. Warm the activity solution in a bead bath at 37°C and set the microscope thermal stage to 37°C (if available).
3. Dry the slide around the fluorescently labeled section without completely drying the tissue to prevent desiccation. Attach the spacer with its opening surrounding the section.
4. When the microscope is ready, fill the chamber with approximately 200 µL LDH enzyme activity assay solution. Record the time of the first solution contact with the section as reaction initiation.
5. Apply a coverslip and press around the spacer perimeter to establish a tight seal. Remove any trapped air. Transfer the slide promptly to the microscope stage at 37°C.
6. Locate a suitable tissue field and acquire the fluorescence images.
7. Without moving the stage position (to ensure image superimposition), change to transillumination settings and record the time delay from reaction initiation to the first activity-staining image acquisition.
8. Acquire the activity-staining series at desired frame interval for an appropriate duration (typically until the rate of change of the intensity stabilizes). Record timestamps and maintain the desired temperature as precisely as possible. Avoid adjusting the stage position or focus during the assay.

### Image postprocessing (Figure 4A-C; Figure 5A-E)

*NOTE: The addition of fluorescent counterstains prior to activity staining provides a powerful method for colocalizing enzyme activity, via formazan intensity, with pixels that correspond to desired tissue structures. For example, Hoechst 33342 is used in this report as a nuclear counterstain, which facilitates specific segmentation of nuclear LDH activity (or non-nuclear activity by subtraction). Choice of fluorescent counterstains can be flexibly determined for the desired purposes of individual experiments. The analyses performed in this report are specific to the testis, but the general schema can be readily adapted to analysis of other tissues*.

**Figure 4.**
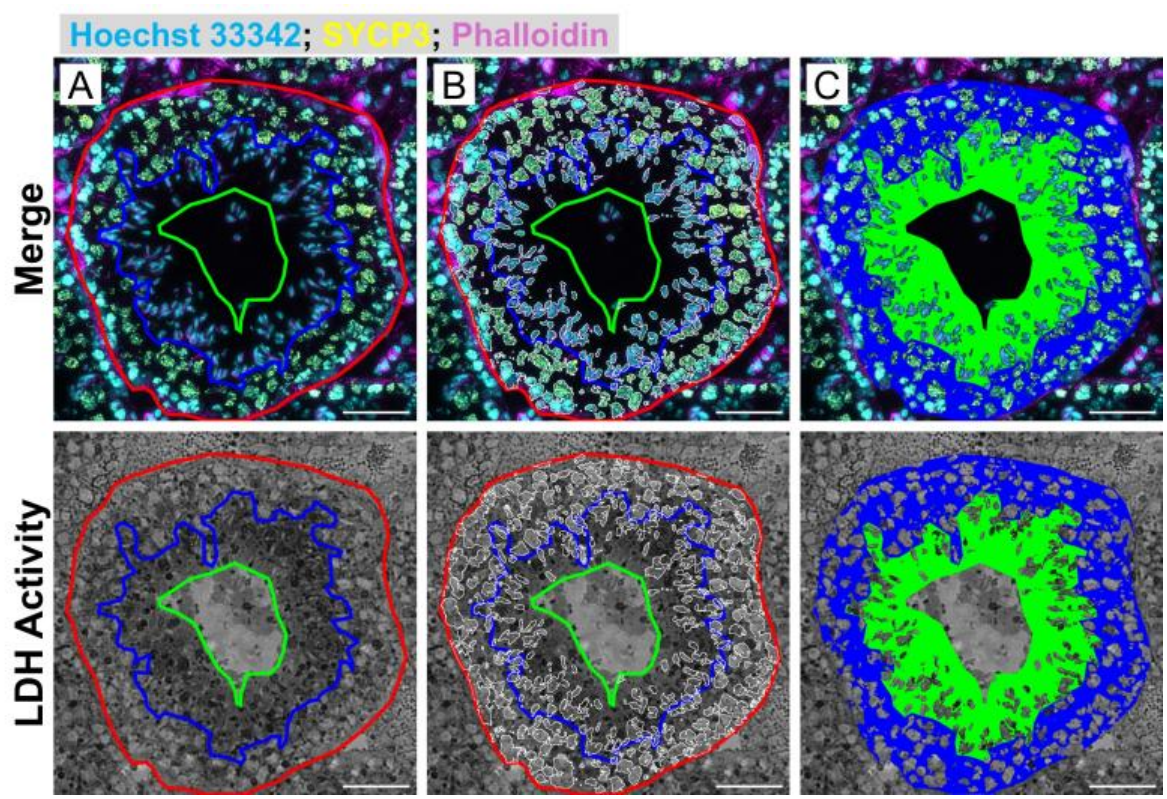
Use of fluorescence labels for regional segmentation of LDH activity. (A) Three ROIs that segment the tubule (red), the mitotic/meiotic from spermiogenic region (blue), and the luminal area (green). (B) Nuclear mask segmentation can be used to identify nuclear regions in the activity staining image (bottom). (C) Cytoplasmic fractions can be obtained by subtraction of the nuclear masks. Scale bars = 50 µm.

**Figure 5.**
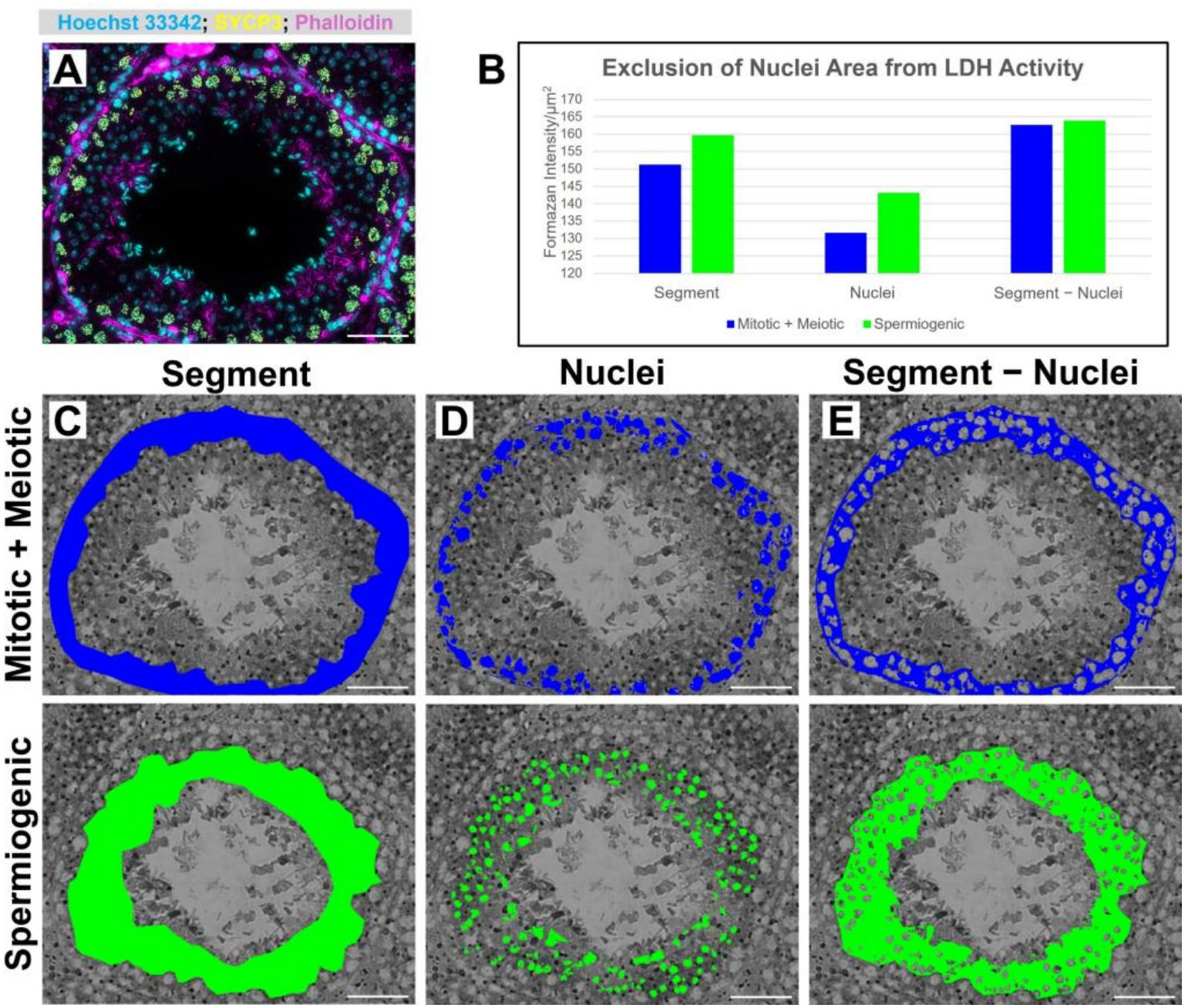
Use of segmented masks to resolve regions of localized LDH activity. (A) Combined image showing fluorescence counterstains. (B) Bar plot showing greater LDH activity (e.g., area-normalized formazan intensity) in the total spermiogenic compartment compared to the total mitotic/meiotic compartment. (C) masks for the whole segment from mitotic/meiotic and spermatogenic regions, respectively. (D) masks from the nuclear-only segments in the mitotic and meiotic regions. (E) Cytoplasmic signal obtained by subtracting the nuclear mask from the whole segment mask. Notably, subtracting the nuclear area from the whole segments (i.e., the remaining cytoplasm) resulted in similar LDH activity staining, indicating that spermiogenic cells may have increased LDH activity in the nucleus by comparison.

1. Export images in a format that supports lossless compression (e.g., Portable Network Graphics (PNG) format).
2. Images in this report were acquired at 8-bit depth. *NOTE: Higher bit depths may be necessary for some staining protocols or if the analysis will involve taking the logarithm of intensity ratios within the image or series of images (e*.*g*., *in composites of multi-image projections)*.
3. For this report, Fiji-ImageJ analysis software (V1.54p) was used, though any software that supports preprocessing, segmentation, detection, and image operations such as pixel-wise subtraction is sufficient. *NOTE: these operations can alternatively be performed using Python with appropriate libraries for handling image numerical data such as Numpy [9] and/or SciPy [10]*.
4. Each tubule was assigned to epithelial stage groups I–V, VI–VIII, or IX–XII based on nuclear morphology and SYCP3 labeling. Specific staging criteria are listed (Supplementary Table 2)[11] .
5. For analysis: A region of interest (ROI) was drawn around each seminiferous tubule using the phalloidin labeling of peritubular myoid cells. A second contour was drawn between SYCP3-positive spermatocyte nuclei as well as spermatid nuclei. A third contour was drawn around the lumen.
6. For stage groups I–V and IX–XII, the lumen contour was drawn using the transillumination image. For stages VI–VIII, the luminal boundary was drawn along the luminal side of condensing spermatid nuclei to exclude luminal flagella using the Hoechst 33342 image.
7. Background was subtracted using a mask from the Hoechst 33342-labeled image. A rolling ball algorithm with a radius of 20 pixels was used. This report used automatic thresholding, and the final image was saved as a binary mask [12].
8. Using these ROIs, ST regional ROIs were constructed for the whole tubule excluding the lumen, the region containing mitotic and meiotic cells, and the region containing spermiogenic cells. The nuclear mask was used to exclude nuclear area from all regions.
9. Activity-staining images were inverted so that dark colored formazan deposits (which normally appear as low-intensity gray-scale values) become high gray-scale values. The mean inverted grayscale intensity was calculated for each nuclear-excluded ROI.

*NOTE: For an ROI containing N pixels, the mean signal is the sum of (I − I*_*i*_*) divided by N, where I*_*i*_ *is the original pixel intensity, and I is the maximum intensity for the image bit depth. This signal can be normalized to a blank transillumination image and/or the ROI area*.

## Representative results

### Description of Epithelial Staging Criteria

The seminiferous epithelium (SE), the site of sperm production in mammals, is a complex and metabolically compartmentalized tissue. Spermatogenesis can be divided into three general phases: 1) mitosis, in which spermatogonial stem cells undergo asymmetric mitotic divisions generating progenitor spermatogonia that differentiate before entering meiosis; 2) meiosis, during which spermatocytes complete meiotic prophase before undergoing two successive divisions to create haploid spermatids; and 3) spermiogenesis, during which round spermatids differentiate and shed the bulk of their cytoplasm to become spermatozoa. Within the SE, germ cells in each phase occupy distinct regions. Mitotic spermatogonia occupy the basal compartment outside the BTB. During meiotic entry, preleptotene spermatocytes transit the BTB to enter the adluminal compartment, where they reside for the remainder of their development. Thus, male germ cells occupy distinct metabolic environments that are dictated by their position within the SE and interactions with Sertoli cells [13,14].

Along the length of the seminiferous tubules in mice, the specific germ cell associations are predictable; based on this, the SE has been subdivided into 12 distinct stages (I-XII) [15]. Much of the information needed for determining the specific stages of the SE in tubule cross-sections can be obtained from a nuclear counterstain alone but is also aided by a variety of other markers [16,17]. One such marker is SYCP3, which labels the synaptonemal complex of meiotic spermatocytes, resulting in a characteristic pattern during meiotic progression [18]. The criteria by which epithelial staging groups were identified are described in Supplementary Table 2. Epithelial stages (ES) were grouped (I-V, VI-VIII, and IX-XII) due to the similarity between stages within each group, and groups were adapted based on previously reported criteria [17]. Identifying ES groups enabled LDH activity to be interpreted within the cyclical organization of the SE, allowing investigation of specific developmental stages of spermatogenic cells.

### Endpoint assay staining of testis epithelial stage groups

I*n situ* LDH activity in three tubule cross-sections representing the three ES groups was measured (Figure 6). Images of the three fluorescent counterstains were combined into one image for each tubule (Figure 6 A-C; Top Panel). Transillumination images of each tubule that showed LDH activity after staining for 20 minutes at 37°C were also collected (Figure 6 A-C; Middle Panel). The same transillumination images were shown using a 16-color lookup table to visually assess the spatial distribution of LDH activity (Figure 6A-C; Bottom Panel).

**Figure 6.**
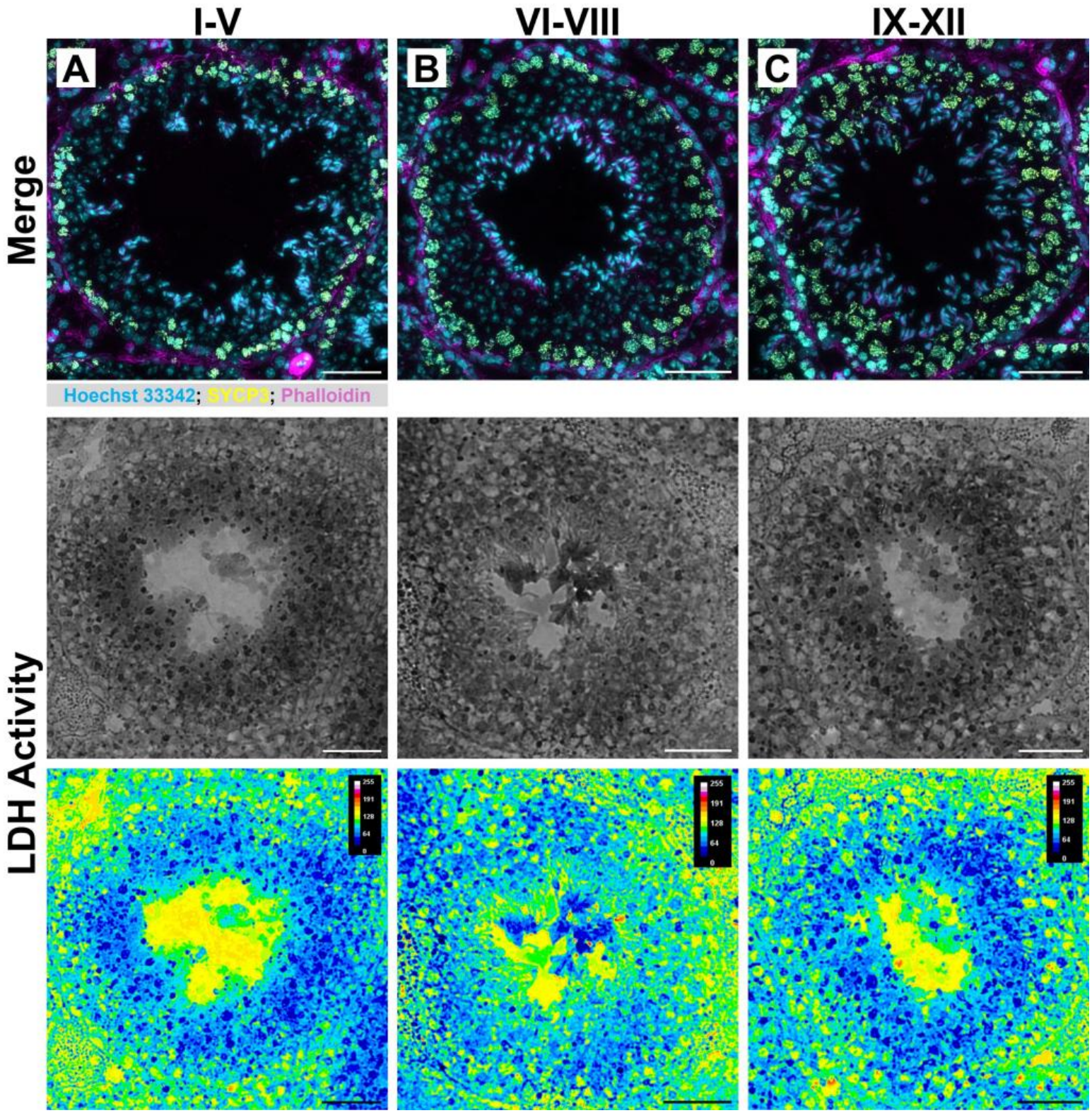
Representative comparison of LDH activity distribution across seminiferous tubule stages. (A) Representative images for tubule stages I-V. Fluorescent counterstains, grayscale images of formazan deposition, and formazan deposition images represented with a 16-color lookup table to highlight intensity distribution (white = 255 gray values; dark blue = 0 gray value). (B) Representative images for tubule stages VI-VIII. (C) Representative images for tubule stages IX-XII. Staging criteria are described in Supplementary Table 2. Scale bars = 50

LDH activity is proportional to the intensity of formazan present in a given ROI, which was measured by the relative grey value of pixels in each transillumination image. A darker pixel value represented more formazan produced in a given area, which was related to the functional capacity of LDH isozymes in that area under saturating conditions. Visual differences in LDH activity between epithelial regions and stage groups suggested that metabolic organization within the SE changed dynamically during male germ cell development.

*In situ* LDH activity was then quantified in seminiferous tubule cross-sections from three CD1 mice (i.e., biological replicates) across ES groups I-V, VI-VIII, and IX-XII (Fig. 7A-C). The three replicates showed similar qualitative patterns of LDH activity across whole ES groups for the three subregions assessed. We then fit a linear mixed-effects model on aggregated data to analyze the effects of replicate, subregion, and tubule stage. For the region of the SE containing mitotic and meiotic germ cells (i.e., spermatogonia and spermatocytes), a linear mixed-effects model revealed a significant effect of ES group on LDH activity (F(1.880, 57.34) = 16.71, P < 0.0001), but no significant effect of tubule replicate (F(12, 24) = 0.2600, P = 0.9907). Tukey’s post hoc comparisons indicated that LDH activity was significantly higher in ES groups VI–VIII (P = 0.0005) and IX–XII (P = 0.0001) relative to ES group I–V, with no significant difference between groups VI–VIII and IX–XII (P = 0.7457; Figure 7D). For the region of the SE containing spermatids (i.e., spermiogenic region), the linear mixed-effects model revealed a significant effect of ES group on LDH activity (F(1.972, 60.15) = 23.76, P < 0.0001), but no significant effect of tubule replicate (F(12, 24) = 0.3546, P = 0.9676). Tukey’s post hoc comparisons indicated that LDH activity was significantly lower in ES group VI–VIII relative to both ES groups I–V and IX–XII (P < 0.0001 for both comparisons), with no significant difference between groups I–V and IX–XII (P = 0.7854; Figure 7E). Collectively, these findings indicate that the spatial distribution of LDH activity within the SE varies with spermatogenic progression.

**Figure 7.**
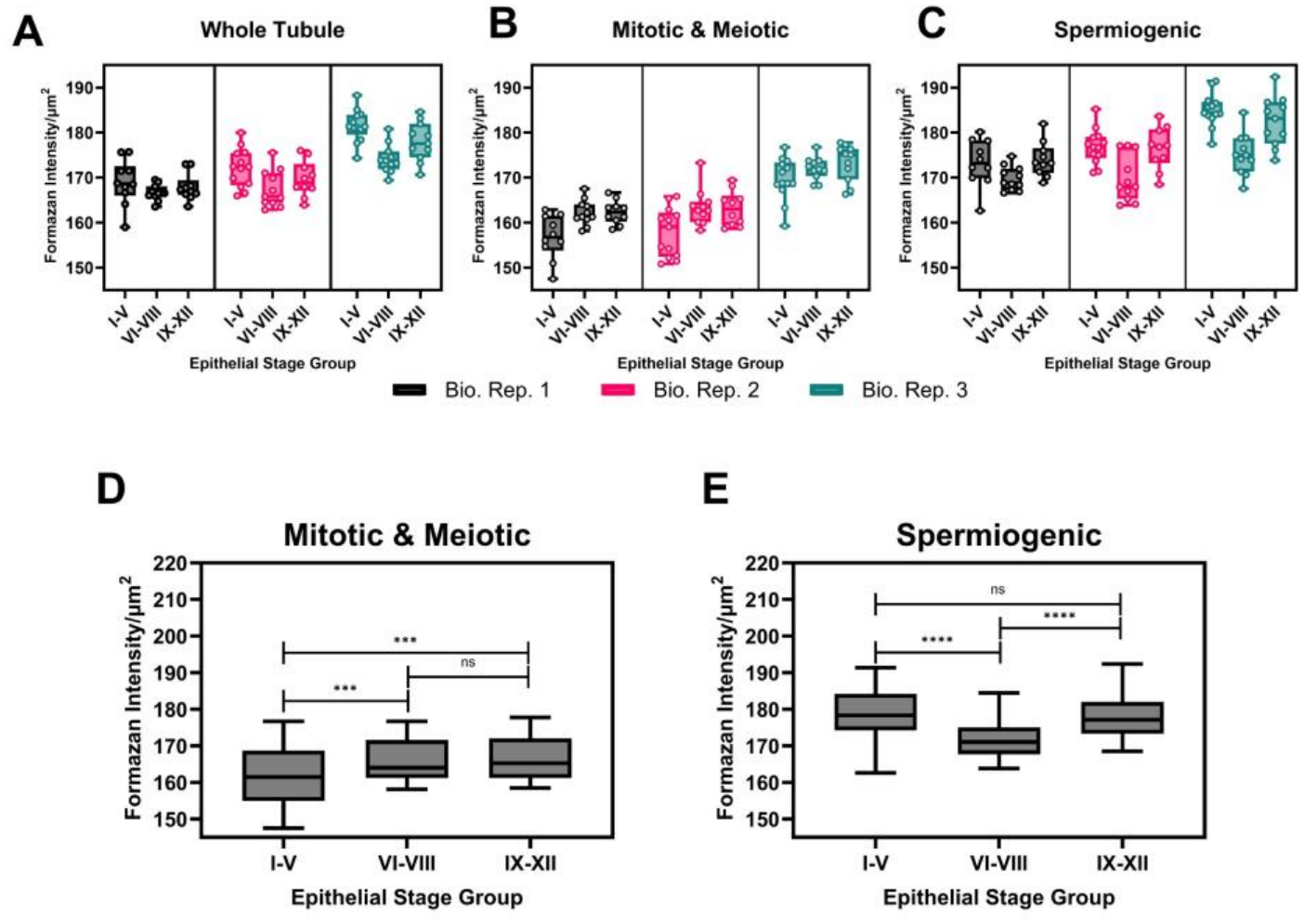
Example analysis of LDH activity distribution across seminiferous tubule stages. (A) Mean formazan intensity from whole tubule segments of nuclear corrected ROI’s from n=3 mice (biological replicates). Individual data points indicate a single tubule. (B) Mitotic and meiotic subsegments from the whole tubule analysis. (C) Spermatogenic subsegments from the whole tubule analysis. (D) Summary of all mitotic and meiotic subsegments for each tubule stage. (E) Summary of all spermiogenic subsegments for each tubule stage. Data were analyzed by fitting a linear mixed-effects model with Tukey’s post-hoc analysis (GraphPad Prism v11.0.1). Error bars in plots indicate the interquartile range. *** p<0.001. ****p<0.0001. ns=not statistically significant.

### Assessment of LDH Activity in *Ldhc* WT, Het, and KO mice

To determine whether genotype-dependent differences in testis-specific *Ldhc* expression altered activity staining patterns, *in situ Ldhc* expression was examined by IIF in *Ldhc* wild-type (WT), heterozygous KO (Het), and KO tubule cross-sections (Fig. 8 A-C). LDHC expression was apparent in WT and HET SE but significantly reduced in KO testes. Notably, the primary antibody showed some apparent off-target binding localized to spermatocyte nuclei.

**Figure 8.**
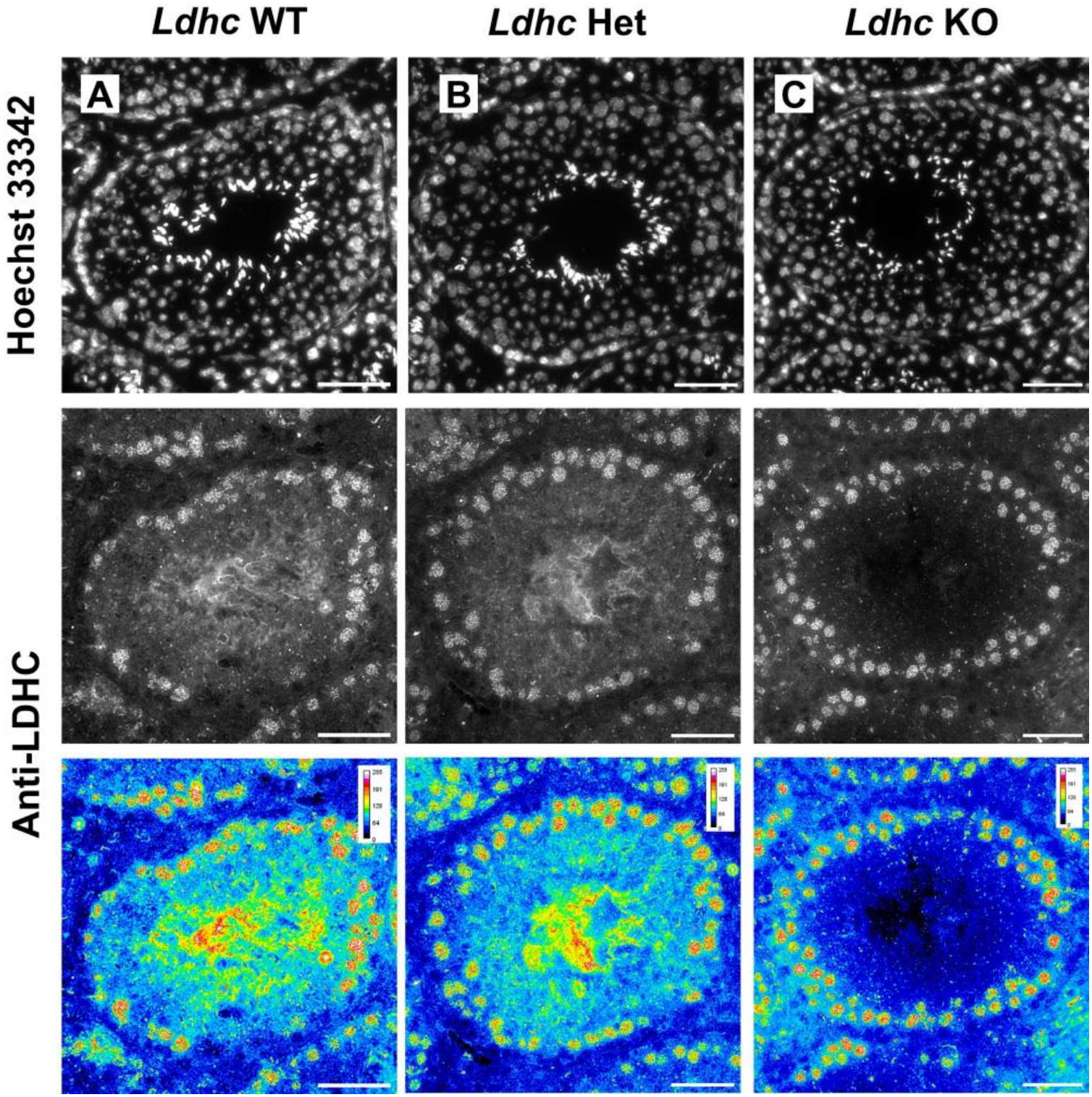
Representative comparison of anti-LDHC indirect immunofluorescence in the seminiferous epithelium. (A) Nuclear counterstain (Hoechst 33342) image of the seminiferous epithelium from a WT mouse (Top). Grayscale image of anti-LDHC indirect immunofluorescence (middle). 16-color LUT representation of anti-LDHC indirect immunofluorescence demonstrating intensity distribution (Bottom; white = 255 gray value and dark blue = 0 gray value). (B) Representative images for *Ldhc* Het. (C) Representative images for *Ldhc* KO. Scale bars = 50 µm.

*In situ* LDH activity was then measured for *Ldhc* WT (17 ST cross-sections from one mouse), *Ldhc* Het (16 and 11 ST cross-sections from two mice), and *Ldhc* KO (12 and 15 ST cross-sections from two mice) mice across ES groups. Representative images are provided (Figure 9A-C). For each cross-section, measurements of LDH activity were collected for the whole tubule as well as nuclear signal-corrected SE sub-compartments (e.g., mitotic/meiotic or spermiogenic regions as defined above). Across ES subgroups, LDH activity appeared to be highest in WT, lower in HET, and lowest in KO (Fig. 10A-D). The limited number of animals used in the assessment precluded rigorous statistical testing, but these qualitative results indicate the method was sufficiently sensitive to identify apparent differences between genotypes.

**Figure 9.**
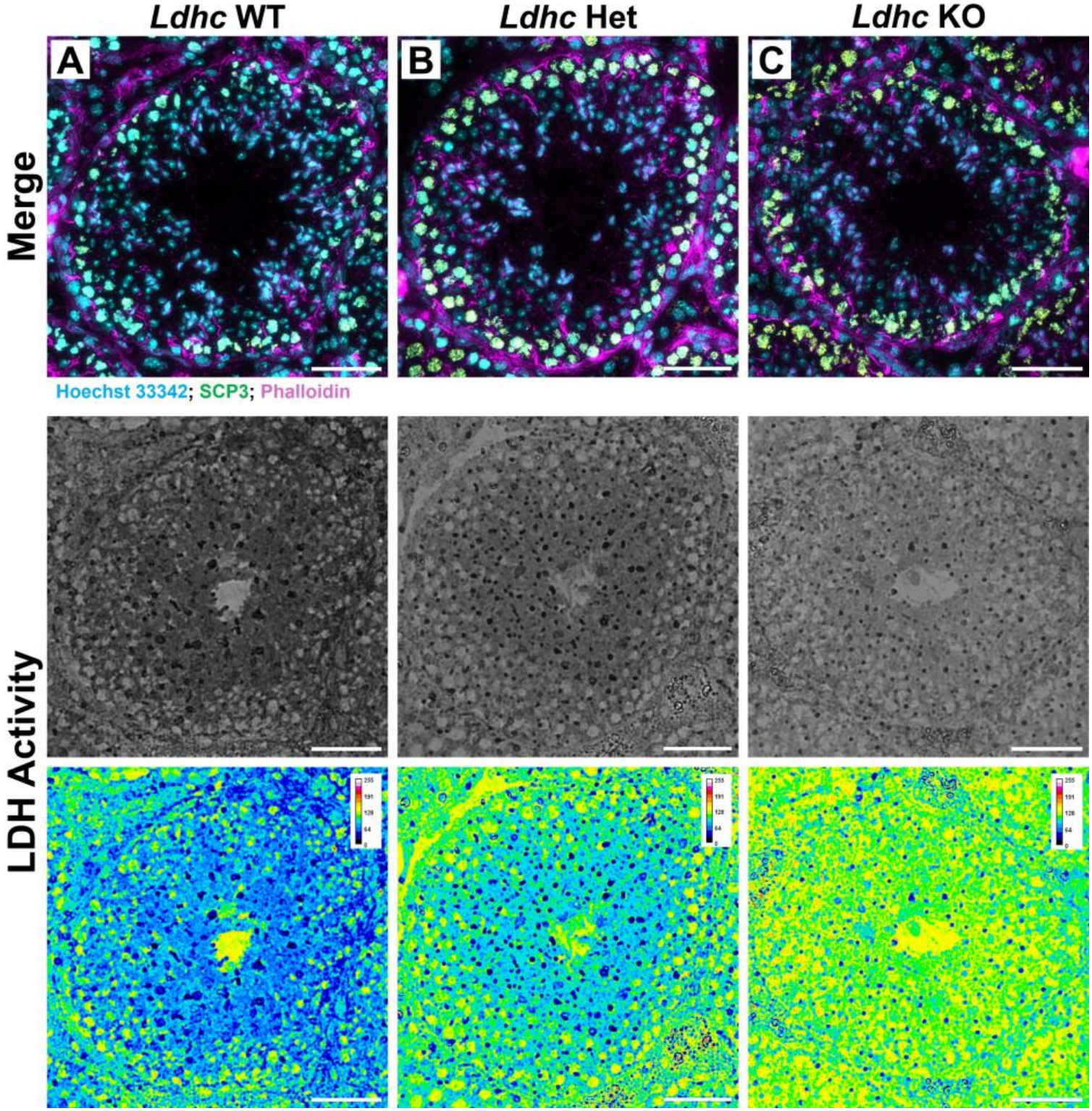
Representative comparison of LDH activity distribution across Ldhc genotypes. (A) Representative images for WT. Fluorescent counterstains (Top), grayscale image of formazan deposition (Middle), and formazan deposition image represented with a 16-color lookup table to highlight the intensity distribution, with white = 255 and dark blue = 0 (Bottom). (B) Representative images for Ldhc-HET. (C) Representative images for Ldhc-KO. Scale bars = 50 µm.

**Figure 10.**
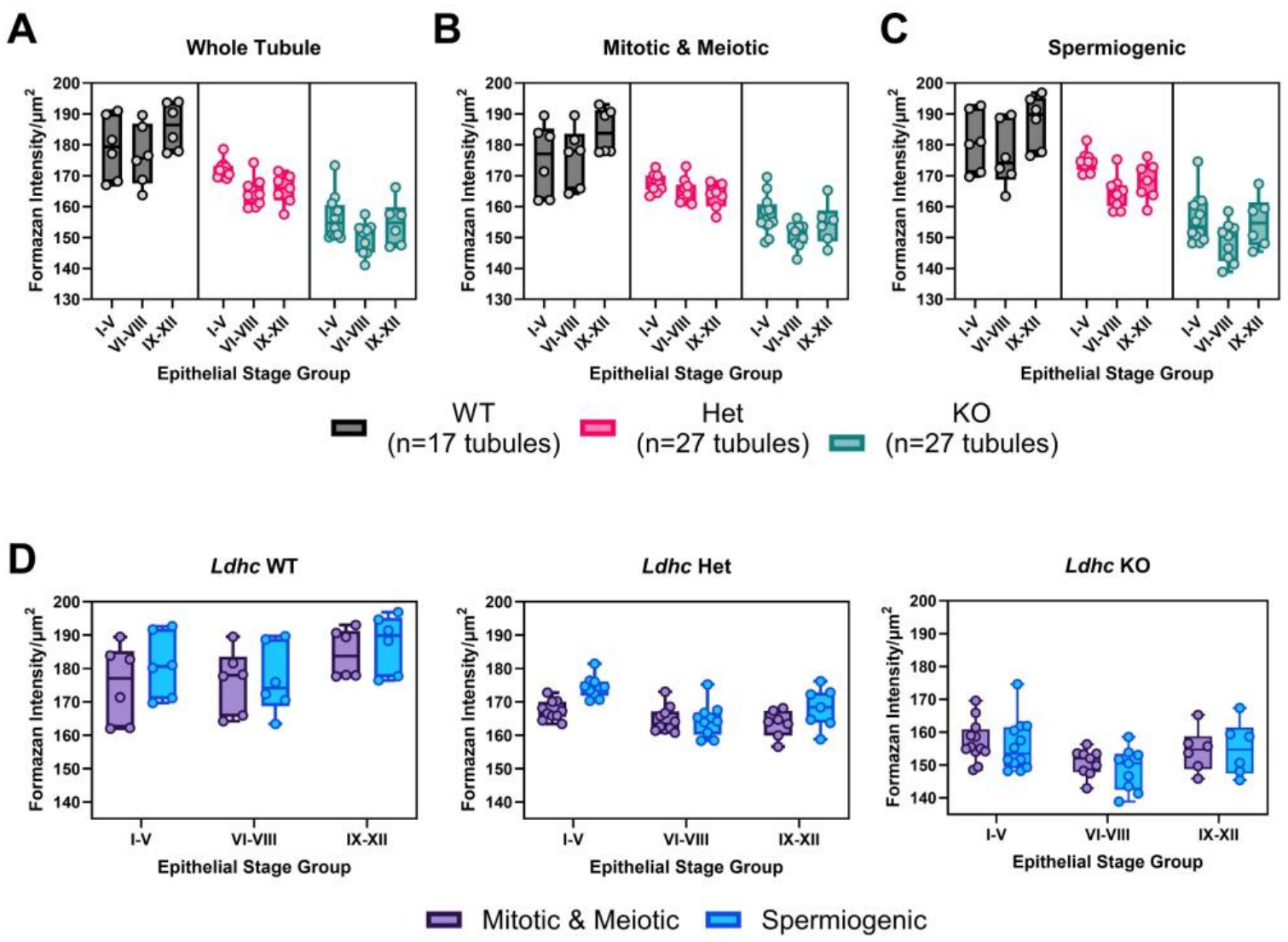
Example analysis of LDH activity distribution across *Ldhc* genotypes. (A) Mean formazan intensity from whole tubule segments of nuclear corrected ROI’s pooled from n=1 mouse (WT) and n=2 mice (HET and KO) with the number of tubules indicated. Individual data points indicate a single tubule. Tubule stages are indicated on the x-axis of the plots. (B) Mitotic and meiotic subsegments from the whole tubule analysis. (C) Spermiogenic subsegments from the whole tubule analysis. (D) Data from (A-C) rearranged to highlight within-genotype distribution patterns. Error bars in plots indicate the interquartile range.

### Troubleshooting

#### Preservation of tissue morphology

The structural integrity of unfixed tissue depends heavily on the conditions used during embedding, freezing, and cryosectioning. Tissue damage may be apparent as tears, vacuoles, or separation of cellular structures within the tissue section. If substantial tissue damage is observed, ensure that the tissue is sufficiently equilibrated with O.C.T. prior to freezing and that the isopentane is cooled to the point of initial crystal formation. Fracturing of tissue blocks during cryosectioning may result from desiccation during storage. Wrapping tissue blocks in parafilm prior to long-term storage mitigates this problem. A PVA-containing buffer is critical for maintaining tissue morphology during staining and washing.

### Weak or nonspecific activity staining

Reaction conditions should be independently optimized for each enzyme and tissue of interest. Weak formazan deposition may be addressed by adjusting substrate and cofactor concentrations, reaction temperature, pH, or incubation time. When little or no staining is observed, a tissue with known activity of the enzyme of interest may be included as a positive control to distinguish inadequate reaction conditions from low endogenous enzyme activity. Substantial formazan deposition in substrate-free controls may indicate endogenous substrate availability or nonspecific reduction of NBT. Substrate-free, cofactor-free, and enzyme inhibitor controls can be used together to assess reaction specificity.

### Image quality and staining artifacts

Residual PVA may produce visible artifacts in transillumination images. If these artifacts are observed, additional washing with ice-cold Tris-HCl buffer following activity staining may be necessary. For time-series assays, trapped air, leakage from the reaction chamber, focal-position changes, and fluctuations in temperature or illumination can compromise measurements of reaction progress. Images should be inspected for these inconsistencies prior to quantitative analysis. Flat-field correction may be employed as needed.

### Optimization of reaction kinetics

Reaction times should be adjusted according to the enzyme activity of the tissue and the sensitivity required for the analysis. Excessive formazan deposition can obscure spatial differences in enzyme activity and reduce the dynamic range of intensity measurements. Preliminary time-series assays can identify an appropriate incubation time for endpoint assays or a suitable time interval for estimating relative reaction rates. The relationship between formazan deposition and enzyme activity should be independently evaluated when quantitative comparisons are intended.

### Adaptation of the method

Alternative substrates, cofactors, electron carriers, and reaction conditions may be used to assess other oxidoreductase reactions. Similarly, fluorescent reporter dyes and immunofluorescence labeling can be adapted to identify tissue-specific structures or cell populations. When alternative labeling procedures require extended incubation times, particularly those associated with indirect immunofluorescence, enzyme activity should be assessed before and after these incubations to determine whether the labeling procedure compromises activity measurements.

## Discussion

Cellular energy transduction provides the physical basis for all cellular functions and is dynamically regulated by cellular signaling transduction, which ultimately controls the dynamics of cell behaviors. The explosion of high-throughput ‘omics-based studies in recent decades consistently supports the notion that energy and signaling transduction systems change together under experimental manipulation, highlighting the need for integrated models of cellular behavior. Methods for studying cell metabolism with cell-type-specific resolution have been highly informative but generally require isolating purified cells or subculturing clonal cells, disrupting and losing native tissue spatial organization [5]. Single-cell spatial transcriptomics and metabolomics provide powerful snapshots of cell-type distributions within reproductive tissues, but they ultimately measure simple molecular abundance and lack information about enzymatic activities, which are often regulated and may not correlate strongly with molecular abundance [18]. Thus, powerful methods for inferring cellular behaviors from ‘omics data are much needed, but their predictions must also be testable in the context of an intact tissue microenvironment.

The oxidoreductase class of enzymes is ubiquitously expressed and serves key functional (and often rate-limiting) roles in nearly every metabolic pathway [19]. The approach outlined here enables quantification of oxidoreductase enzyme activity with single-cell or ROI selective resolution in complex reproductive tissues. While this report investigated LDH activity in the seminiferous epithelium of the mouse testis as a proof of concept, this approach can be flexibly leveraged for any other oxidoreductase enzyme in any species or tissue of interest after preliminary optimization of reaction conditions. Typically, the only changes needed to accommodate an alternative reaction affect the choice of substrate, cofactor, and, in some cases, the pH of the staining solution. Additionally, this method facilitates co-staining with small-molecule reporter dyes or immunofluorescence, enabling correlation of additional spatial information, such as cell-type-specific markers, with key metabolic enzyme activities. This approach resembles other biochemical methods we previously developed for bulk screening of metabolite oxidation in live cells [20,21].

However, there are notable limitations. The approach requires unfixed tissue, which may necessitate substantial optimization to identify conditions that minimize damage while preserving the native structure, particularly for delicate reproductive tissues with high water content. Additionally, because only one substrate can be tested per section, serial sectioning is required if multiple substrates or conditions are desired. This ultimately constrains the ability to obtain multiplexed information about multiple metabolic pathways from a single section. Finally, calibrating enzyme activities for quantitative analysis may be difficult because standardized reaction conditions cannot be set up, though this may still be achievable using purified enzymes for the reaction of interest.

The method described in this report is a straightforward, cost-effective means to generate hypotheses and/or validate the findings of large-scale spatial ‘omics data. The method can be easily adapted to any tissue, cell type, or oxidoreductase reaction of interest. The approach benefits from decades of use in other tissues that provide an extensive catalog of predefined reaction conditions and other biochemical staining procedures [22]. The method is also used in unfixed tissues, which retain physiologically meaningful morphological dimensions, unlike fixed and/or dehydrated tissues, which often differ greatly from the native state. The method can be performed as an endpoint assay, facilitating large numbers of samples or a range of reaction conditions, or as time-series imaging on the same sample, enabling direct quantification of enzyme kinetics for modeling with the added benefit of spatial resolution within the tissue. Together, these features make it a strong complement to ‘omics approaches, where it can support hypothesis development or assess whether observed changes in expression patterns lead to meaningful changes in activity.

