## Supplementary Table 1 for "Measuring Spatially Resolved Metabolic Enzyme Activity in Reproductive Tissues"

Table 1. Reagents, supplies and equipment

| **Name of material or equipment** | **Company** | **Catalog number** | **Comments or description** |
| --- | --- | --- | --- |
| 1-Methoxy-5-methylphenazinium methyl sulfate | Sigma-Aldrich | M8640 | 1-methoxyPMS electron mediator; 0.76 mg per batch. |
| 2-Methylbutane | Fisher Chemical | O3551-4 | 50–100 mL for the freezing apparatus. |
| Aluminum foil | NA | NA | Precut and prelabelled for frozen blocks. |
| Antifade mounting medium | Invitrogen | P36934 | ProLong Gold Antifade Reagent used in this report. Other alternatives are fine. |
| Bead or water bath | NA | NA | 37°C for embedding tubes and activity solution. |
| Beakers | NA | NA | Two for freezing; additional beaker for buffer preparation. Caution: Use thermally stable material such as borosilicate glass with liquid nitrogen. |
| Centrifuge Tube | Avantor | 21008-216 | 15 mL for activity-solution preparation. |
| Charged microscope slides | Globe Scientific INC. | 1354W | Charged slides necessary for section retention during sectioning. |
| Coverslips | Corning | 2975-245 | Dimensions and thickness  Thickness number 0 or 1  24 x 50 mm |
| Cryomolds | NA | NA | Size [well size = 2 x 2 cm] |
| Cryostat | NA | NA | Chamber at or below −20°C. |
| Deionized water | NA | NA | For buffer and stock preparation. |
| Dimethylformamide | Sigma-Aldrich | 227056 | 70% solution for NBT stock. |
| Double-sided adhesive sheet | Dynta or alternative | X00375M1GH | For attachment of the silicone spacer. |
| Fiji image-analysis software | NA | NA | Version 1.54p used in this report. |
| Hoechst 33342 nuclear stain | Sigma-Aldrich | H3570 | Stock conc = 1 mg/mL in ethanol. |
| Hot plate/magnetic stirrer | Onilab | 8050101212 | For buffer preparation. |
| Image-acquisition software | Zeiss | Zen Blue Lite | Zeiss Zen 2 (blue edition) version 3.7 used in this report. |
| Large Forceps and/or hemostats | NA | NA | Tissue transfer and handling. |
| Liquid nitrogen and containers | Nalgene | NA | Two containers for the freezing apparatus. |
| Magnesium chloride | Sigma-Aldrich | M8266 | Anhydrous used in this report. Adjust for different MW or heptahydrate if used. |
| Microcentrifuge tubes | VWR | 20170-038 | 1.7 mL for embedding-gradient solutions. |
| Microscope Objective | Zeiss | NA | 20× LD Plan-Neofluar; numerical aperture 0.4. |
| Nicotinamide adenine dinucleotide | Sigma-Aldrich | N1511 | Oxidized β-NAD⁺ |
| Nitroblue tetrazolium chloride | Sigma-Aldrich | N6876 | NBT; 50 mg/mL stock. |
| Optimal cutting temperature compound | Tissue-Tek | 4583 | OCT embedding compound |
| Permanent Markers | Sharpie | NA | Sample and foil labeling. |
| pH measurement equipment | Apera Instruments | PH700 | Apera PH700 pH/mV Meter used in this report. |
| Phalloidin fluorescent conjugate | Invitrogen | A34055 | 0.5 µg/mL |
| Phase Contrast Microscope | NA | NA | Zeiss Axiovert.Ai with Axiocam 702 mono used in this report. |
| Phosphate-buffered saline | NA | NA | 1× PBS for the demonstrated collection and embedding workflow. Standard formulation (no Ca^2+^ or Mg^2+^). |
| Polyvinyl alcohol | Sigma-Aldrich | 341584 | 5% weight/volume in buffer.  Mw 89,000-98,000, 99+% hydrolyzed |
| SCP3 direct antibody AF-488 conjugated | Abcam | ab205846 | Direct immunofluorescence; 1:200.  Monoclonal/mouse |
| Sealing film | Amcor | PM-996 | Parafilm for sealing OCT/tissue blocks to enhance longevity in freezer. |
| Sodium azide | Sigma-Aldrich | S2002 | Prevents bacterial contamination of Buffer during storage. |
| Sodium DL-lactate | Alfa Aesar | L14500 | LDH reaction substrate |
| Sodium hydroxide | BDH | 1310-73-2 | 1.0 M for pH adjustment. |
| Sodium Oxamate | ThermoScientific | A16532.14 | LDH reaction competitive inhibitor |
| Tris-HCl | Sigma-Aldrich | 648317 | 0.2 M stock at pH 7.2; for endpoint assay wash steps |
| Vortex mixer | Onilab | 8051102000 | Dissolution of activity-solution reagents. |
