## Supplementary Table 2 for "Measuring Spatially Resolved Metabolic Enzyme Activity in Reproductive Tissues"

Table 2. Epithelial stage grouping criteria

| **Stage group** | **Spermatocyte features** | **Spermatid features** |
| --- | --- | --- |
| I–V | SCP3-positive pachytene spermatocytes adjacent to basal spermatogonia; increasing size toward stage V. | Round spermatids present; condensing spermatids arranged in bundles. |
| VI–VIII | Large, brightly SCP3-positive pachytene spermatocytes and small, dimly SCP3-positive spermatocytes near the basement membrane. | Round spermatids present; condensing spermatids begin to align at stage VI and align along the luminal edge at VII–VIII. |
| IX–XII | Small SCP3-positive pre-pachytene spermatocytes along the basement membrane; larger pachytene spermatocytes move adluminally toward XII. | One spermatid cohort present. |
